# Counterintuitively Enhanced Masking Performance in Adults Born Preterm

**DOI:** 10.64898/2026.12.08.772225

**Authors:** Elif Sude Bayram, Nisanur Bilgiç, Gülsüm Tuba Su, Zahide Pamir

## Abstract

Preterm birth is associated with long-lasting differences in visual perception, yet the underlying neural mechanisms remain largely unknown. One potential mechanism is cortical recurrent processing, which continues to develop after birth and may therefore be vulnerable to prematurity. We investigated whether adults born preterm differ from term-born adults in object substitution masking (OSM), a paradigm commonly used to examine recurrent visual processing. Participants completed an OSM task involving a four-dot mask with varying trailing mask durations and a visual assessment battery to evaluate whether differences in masking performance reflected broader differences in visual functioning. Adults born preterm demonstrated significantly higher target-identification accuracy than term-born adults. Accuracy decreased with mask duration in both groups, with no significant group-by-duration interaction. The group difference was observed only when both the target and mask were darker than the gray background, but not when both were lighter. Exploratory analyses of gestational-age subgroups revealed that the very preterm group (28 to less than 32 weeks) showed the highest accuracy, whereas performance in the extremely preterm group (less than 28 weeks) was closer to that of the term-born group, indicating a non-linear relationship with gestational age. Reaction times did not differ significantly between groups, although they were numerically shorter in the preterm group, particularly in the very preterm subgroup. No significant group differences were observed in the visual assessment measures. These findings suggest that preterm birth may be associated with long-lasting, polarity-dependent alterations in recurrent visual processing, which may contribute to long-term visual-perceptual differences in preterm-born adults.

## 1. Introduction

An estimated 13.4 million babies were born preterm worldwide in 2020, accounting for more than one in ten live births (Ohuma et al., 2023). Advances in neonatal care have substantially improved survival, and increasing numbers of individuals born preterm are now reaching adulthood (Bradley et al., 2025; Allen et al., 2010). Nevertheless, the long-term consequences of preterm birth for brain development remain largely unknown, particularly among individuals who are otherwise healthy.

Preterm birth occurs before 37 completed weeks of a typical 40-week gestation. The World Health Organization (2023) classifies preterm birth into three categories as extremely preterm (before 28 weeks), very preterm (28 to less than 32 weeks), and moderate-to-late preterm (32 to less than 37 weeks). The period during which preterm birth may occur is critical for structural and functional brain maturation (Volpe, 2000; Wallois et al., 2020; Nelson et al., 2015). During this period, fundamental processes including neuronal differentiation, oligodendrocyte maturation, synaptic pruning, cortical folding, myelination, and the organization of large-scale neural networks take place (Volpe, 2000; White et al., 2024; Zivaljevic et al., 2024). Significant changes also occur in cortical and subcortical regions (Huang et al., 2009; Contro et al., 2023), alongside the continued maturation of thalamocortical connections (Krsnik et al., 2017). Also, preterm birth interrupts the developmental sequence by prematurely exposing the developing brain to sensory stimulation and environmental stressors in the outside world (Zivaljevic et al., 2024). Consequently, brain maturation may deviate from its typical trajectory, potentially resulting in lasting alterations in brain structure and function that extend into adulthood (Peterson, 2003; Brumbaugh et al., 2016; Sa de Almeida et al., 2021).

Preterm birth is associated with a range of motor, cognitive, sensory and perceptual difficulties (Johnson and Marlow, 2017; Ream and Lehwald, 2018; Crump, 2020). Visual perceptual difficulties are among the frequently reported outcomes, with motion perception and visuospatial processing appearing particularly vulnerable (Lind et al., 2020; MacKay et al., 2005; Atkinson and Braddick, 2007; Taylor et al., 2009). Deficits have also been documented in biological motion sensitivity, visuospatial working memory, depth perception, and visual attention (Foreman et al., 1997; Caravale et al., 2005; Jakobson et al., 2006; Taylor et al., 2009). These difficulties persist even after controlling for IQ and ocular complications (Butcher et al., 2012). Moreover, poorer performance on certain visual tasks has also been reported in preterm-born adults (Harris et al., 2025; Woodward et al., 2022), suggesting that the effects of prematurity may extend beyond developmental delays and persist into adulthood. Such difficulties may also have broader functional implications, given their reported associations with academic performance in mathematics and reading (Perez-Roche et al., 2016).

Despite reported behavioral difficulties following preterm birth, the underlying neural mechanisms remain poorly understood. One prominent account proposes that prematurity disproportionately affects the dorsal visual stream, which primarily processes spatial properties such as location and motion, compared with the ventral stream, which is more closely associated with processing object properties such as color and shape (Atkinson and Braddick, 2007; Haxby et al., 1991; Goodale, 2013). Although developmental evidence suggests greater vulnerability of the dorsal stream (Braddick et al., 2003; Grinter et al., 2010), findings in preterm-born populations remain inconsistent, with studies reporting impairments in both dorsal- and ventral-stream functions (Taylor et al., 2009; Geldof et al., 2014). Functional neuroimaging evidence is similarly limited, with reported activation differences not systematically examined in relation to the two visual streams (Chaminade et al., 2013). Furthermore, studies in preterm-born children and adolescents have reported increased recruitment of brain regions beyond those directly associated with visual processing, potentially reflecting compensatory mechanisms (Lind et al., 2020, 2021). However, neither the dorsal-stream nor the compensatory account is strongly supported by convincing empirical evidence in the existing literature.

Visual perception emerges through the integration of feedforward sensory information transmitted from the retina to higher cortical areas and recurrent signals mediated by feedback and horizontal connections across the visual hierarchy (Lamme et al., 1998). Visual masking provides a behavioral approach to studying recurrent processing. In object substitution masking (OSM), a form of common-onset masking, a target and mask are presented simultaneously, but the target disappears while the mask remains visible, impairing target identification. This effect has been attributed, at least partly, to disruption of recurrent feedback processes involved in consolidating the target representation (Enns and Di Lollo, 2000; Fahrenfort et al., 2007; Kotsoni et al., 2007).

Although major visual pathways exhibit adult-like organization by term birth, their functional development continues throughout late gestation and beyond (Ayzenberg and Arcaro, 2026). Nakashima et al. (2021) found that infants younger than seven months were less susceptible to masking than older infants and adults. The authors suggested that this reduced susceptibility reflects the immaturity of recurrent visual processing early in life. Given that visual cortical feedback connections undergo a more prolonged period of development than feedforward connections (Burkhalter, 1993; Batardière et al., 2002), recurrent processing may be particularly vulnerable to disruption by preterm birth, which alters the timing and conditions of typical brain development.

If preterm birth disrupts the maturation of feedback mechanisms, preterm-born adults may exhibit reduced susceptibility to visual masking, resulting in better target identification under masking conditions than term-born controls, as observed in younger infants (Nakashima et al., 2021). Such counterintuitively better performance would not necessarily indicate a perceptual advantage but could instead reflect atypical development of recurrent visual processing, particularly feedback mechanisms involved in visual perception. The present study investigates this possibility by comparing psychophysical masking responses between preterm-born and term-born adults.

## 2. Methods

### 2.1. Participants

A total of 44 adults participated in the study. Two participants were excluded from the analyses. One participant had overall accuracy more than two standard deviations below the sample mean, while another failed to respond on 61 of the 500 experimental trials (12.2%). The final sample consisted of 42 participants, including 22 term-born adults (18 females, 4 males; mean age = 23.23 years, SD = 2.45; 37–41 weeks of gestation, M = 39.32, SD = 1.13) and 20 preterm-born adults (14 females, 6 males; mean age = 21.85 years, SD = 3.90; 26–36 weeks of gestation, M = 31.85, SD = 3.79). Sex was self-reported by participants. Sex was not included as a factor in the analyses because the sample was predominantly female and too small for sex-based comparisons. Among the preterm-born participants included in the analyses, 11 were classified as moderate-to-late preterm (mean gestational age = 35.00 weeks, *SD* = 1.00, range = 34–36 weeks), five as very preterm (*M* = 29.00, *SD* = 1.41, range = 28–31 weeks), and four as extremely preterm (*M* = 26.75, *SD* = 0.50, range = 26–27 weeks). Control-condition-specific exclusions are described below and did not affect the OSM analyses.

Participants were aged 18–35 years and had no reported ocular or neurological conditions. The study was approved by the Bilkent University Ethics Committee (approval no. 493, date: 18 January 2024), and all participants provided written informed consent prior to the experiment.

### 2.2. Design Considerations and Sample Size

The required sample size was determined through a power analysis conducted using G*Power (version 3.1.9.7; Faul et al., 2009), based on the study by Eryigit-Madzwamuse et al. (2015), which, like the present study, compared preterm-born and term-born adults using the Visual Search and Attention Test. The largest group difference in that study was observed on the Visual Search and Attention Test. Although the unadjusted Cohen’s *d* was 0.78, the group difference increased to 1.15 standard deviation units after adjustment for prenatal complications, small-for-gestational-age status, multiple birth, and family socioeconomic status. Given that our sample consisted exclusively of university students without reported complications during or after birth, we considered the covariate-adjusted group difference a more appropriate reference for estimating the expected effect size in our relatively homogeneous sample. Using this effect size, a power analysis for a two-tailed independent-samples t-test indicated that a minimum of 13 participants per group (26 in total) would be required to achieve 80 percent statistical power at an alpha level of .05. Moreover, a comparable behavioral study by Datin-Dorrière et al. (2021), which investigated visual distractor suppression in preterm-born children, included 22 preterm-born children and 21 term-born controls. Taking these sample sizes into consideration, the present study aimed to recruit 20 participants per group, yielding a total target sample of 40 participants, and collected data from 44 participants in total, accounting for possible exclusions.

### 2.3. Stimuli and design

The experiment was implemented in Python (2.6.1) using the Pygame library. Stimuli were presented on a 31.5-inch LCD monitor (Philips 32E1N1800LA, 3840 × 2160 pixels, 60 Hz refresh rate) at a viewing distance of 65 cm, with head position stabilized using a chin rest. Testing took place in a quiet, dark room, and responses were collected using a computer keyboard.

The stimuli, adapted from Di Lollo et al. (2000), are shown in panel A of Figure 1. The display consisted of 16 discs arranged in a 4 × 4 grid within a 4.82^◦^ × 4.82^◦^ area centered on the screen, against a uniform gray background (approximately 70 cd/m^2^). The luminances of the black and white stimulus elements were approximately 1.5 and 252.5 cd/m^2^, respectively. Each disc subtended 0.61^◦^ in diameter, with a segment corresponding to one-quarter of its diameter (0.15^◦^) removed from a randomly selected side (up, down, left, or right). One disc served as the target and was surrounded by four dots, each 0.19^◦^ in diameter, positioned at the corners of an imaginary square. The center-to-center distance between the target and each dot was 0.57^◦^, yielding an edge-to-edge separation of 0.17^◦^. The remaining 15 discs served as unmasked distractors.

**Figure 1:**
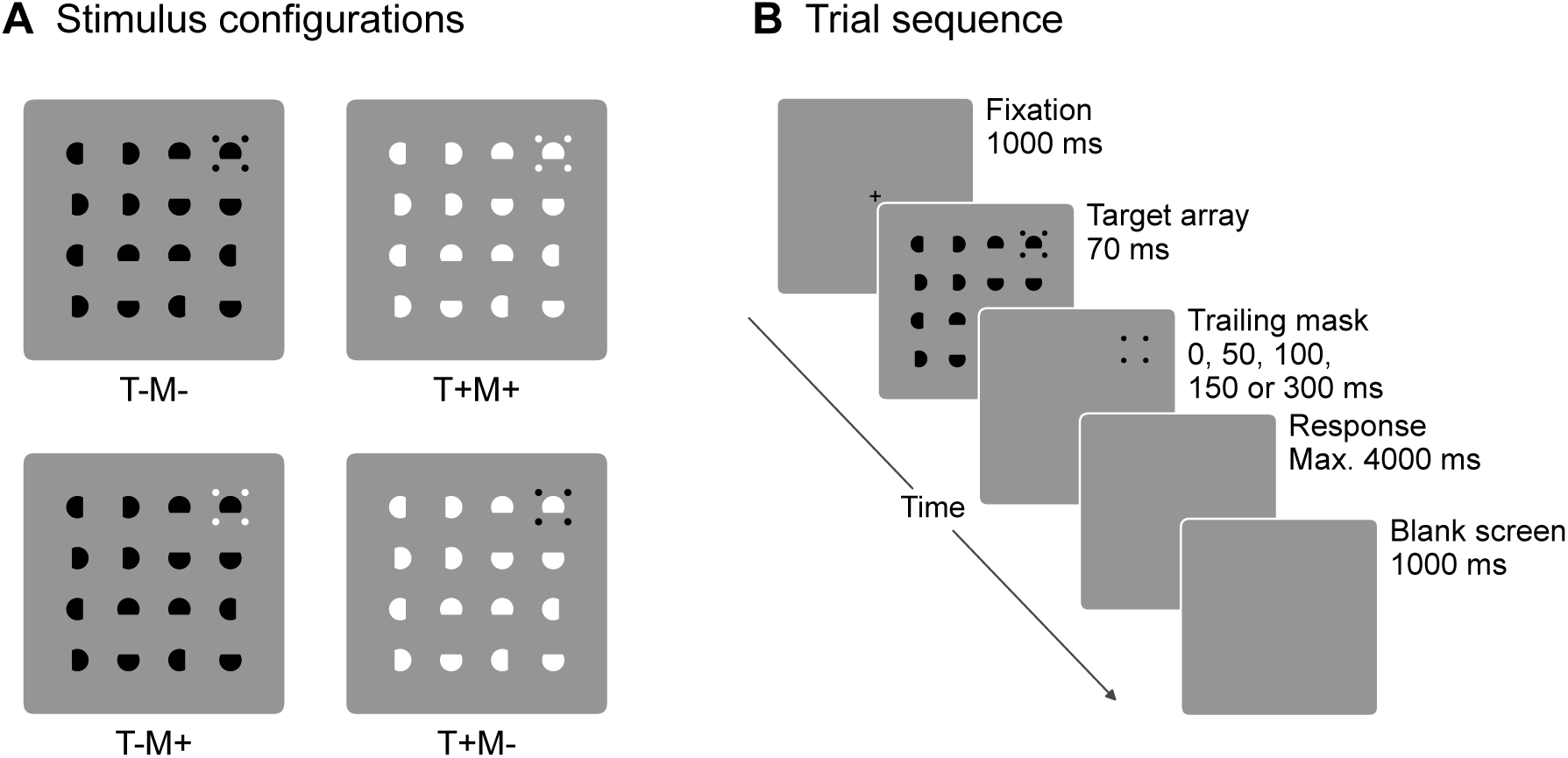
Schematic representations of stimulus configurations and trial sequence. (A) The four target–mask contrast polarity combinations, grouped by whether target and mask had the same or opposite polarity. T denotes target and M denotes mask; minus and plus signs indicate luminance decrements and increments relative to the gray background, respectively. Target location and stimulus orientations are held constant across examples to illustrate the polarity manipulation. (B) An example trial in the T−M− condition. A fixation cross was presented for 1000 ms, followed by the target array and four-dot mask for 70 ms. The array then disappeared, while the mask remained for an additional 0, 50, 100, 150, or 300 ms. At 0 ms, the array and mask disappeared simultaneously. Participants reported the direction of the target’s missing segment within 4000 ms using the arrow keys. A blank gray screen was presented for 1000 ms following the response.

Target and mask contrast polarity against the background were also manipulated, producing four conditions: black target–black mask (T−M−), white target–white mask (T+M+), black target–white mask (T−M+), and white target–black mask (T+M−). Example stimulus configurations for the four polarity conditions are shown in Figure 1. The experiment followed a 2 (Group: preterm, term) × 4 (Target–Mask Polarity Combination) × 5 (Trailing Mask Duration: 0, 50, 100, 150, and 300 ms) mixed factorial design, with group as the between-subjects factor. Participants completed 500 experimental trials.

### 2.4. Procedure

Participants first completed two training sessions. In the first session (20 trials), the target array and four-dot mask were presented for 300 ms, followed by the mask alone for 120 ms, using the two same-polarity combinations. Overall accuracy was displayed at the end of the session, and participants were required to achieve at least 90% accuracy to proceed to the second session. The session was repeated until this criterion was met. In the second session (10 trials), participants were familiarized with the timing of the main experiment, using the same presentation durations and all four target–mask polarity combinations.

Each trial began with a central black fixation cross presented for 1000 ms, followed by the target array and four-dot mask presented for 70 ms. After the array disappeared, the mask remained visible for an additional 0, 50, 100, 150, or 300 ms. Target location varied across the 16 grid positions, with trial order randomized. The trial sequence is illustrated in panel B of Figure 1.

Participants reported the orientation of the target’s missing segment using the corresponding arrow key. They were instructed to respond as quickly and accurately as possible and to guess when uncertain. Responses were accepted for up to 4000 ms. Trials without a response were scored as incorrect. After the response, or after 4000 ms without a response, a blank gray screen was presented for 1000 ms before the next trial. No feedback was provided during the main experiment. All conditions were completed in a single session lasting approximately 25 minutes.

An additional control condition was included to assess accuracy without a mask, providing a comparison for the two same-polarity masking conditions. It comprised two cue–target polarity combinations: C−T− and C+T+, where C denotes the cue and T denotes the target. Following a fixation period of 1000 ms, a four-dot cue indicating the target location was presented for 180 ms. The cue then disappeared, and the target array was presented for 70 ms without a mask. The cue and target were both luminance decrements in C−T− trials and both luminance increments in C+T+ trials, relative to the gray background. Example trial sequences for the masking and control conditions are shown in panel A of Figure 3. Each participant completed 10 trials per combination, randomly intermixed with the 500 experimental trials. One term-born participant was excluded from the control-condition analyses because they did not respond on 19 of the 20 control trials. Two other term-born participants scored below the four-alternative chance level (.25) in one control combination each; only the affected combination was excluded for each participant, while their data in the other combination were retained. The final sample for each combination comprised 20 term-born and 20 preterm-born participants.

### 2.5. Visual function assessment

Participants also completed a computer-based visual assessment battery using Angular Indication Measurement (AIM) and Foraging Interactive D-prime (FInD) tasks (Bex and Skerswetat, 2021; Skerswetat et al., 2024). The battery was included to assess whether the groups differed more generally in visual function, independently of OSM performance. It included measures of visual acuity, stereoacuity, motion and pattern processing, interocular summation, and face discrimination. AIM visual acuity was measured separately for the right eye, left eye, and binocular viewing from a distance of 300 cm. The remaining tasks were completed from 67 cm. Motion and pattern performance was summarized using internal noise and sampling efficiency, while the interocular summation task provided balance point, scale, and slope estimates. The FInD Face task provided false-alarm rate, threshold, and slope measures. The battery was administered using the same general adaptive framework described for AIM and FInD measures (Neupane et al., 2024; Walter and Bex, 2024). One term-born participant did not complete the visual assessment battery because they were unavailable for the testing session; analyses of the battery therefore included 21 term-born and 20 preterm-born participants. Responses were made with a computer mouse, and all tasks were completed with habitual optical correction where applicable. The untested eye was covered with an eye patch during monocular acuity testing, and red–blue anaglyph glasses were worn for the stereoacuity and interocular summation tasks. The battery tasks were administered in a randomized order. The battery was run in MATLAB R2024a (The MathWorks) using Psychtoolbox-3 and took approximately 60 minutes to complete.

### 2.6. Statistical analysis

#### 2.6.1. OSM analyses

Analyses were conducted in JASP (Version 0.95.3). When Mauchly’s test indicated a violation of sphericity, Greenhouse–Geisser corrections were applied. Mean accuracy was analyzed using a 2 (Group: term, preterm) ×4 (Target–Mask Polarity Combination) ×5 (Trailing Mask Duration) mixed-design ANOVA, with group as the between-subjects factor and polarity combination and mask duration as within-subjects factors. To further examine whether the effect of trailing mask duration differed between groups depending on contrast polarity, we also conducted separate 2 (Group) ×5 (Trailing Mask Duration) mixed-design ANOVAs for each contrast polarity condition. When a separate ANOVA showed a significant main effect of group, the groups were compared at each mask duration using independent-samples Student’s *t* tests (Shapiro–Wilk tests indicated no significant deviations from normality), with Bonferroni correction for the five comparisons within that condition.

The primary analyses compared term-born and preterm-born participants. To examine whether accuracy differed across the three preterm subgroups, we additionally conducted an exploratory 4 (Gestational-Age Group: term, moderate-to-late preterm, very preterm, extremely preterm) ×4 (Target–Mask Polarity Combination) ×5 (Trailing Mask Duration) mixed-design ANOVA.

RTs in correct trials were also compared across groups and conditions. RTs were calculated relative to target offset and were analyzed using the same Group × Polarity Condition × Trailing Mask Duration mixed-design ANOVA as for accuracy.

Control-condition accuracy was compared between groups separately for C−T− and C+T+ using Mann–Whitney *U* tests. The resulting *p* values were Bonferroni-adjusted for the two comparisons.

#### 2.6.2. Visual assessment analyses

Visual assessment measures were compared between term and preterm groups using Mann–Whitney *U* tests, as several measures deviated from normality. Exploratory one-way ANOVAs compared the three preterm subgroups separately for each measure. The battery comprised 16 measures, and *p* values were Bonferroni-adjusted across the 16 comparisons within each set of analyses. Post hoc comparisons within each ANOVA were adjusted separately using the Bonferroni correction.

## 3. Results

### 3.1. Object substitution masking

Accuracy in the OSM task across the four target–mask polarity conditions is shown in Figure 2. The main effect of group was significant (*F*(1, 40) = 4.94, *p* = .032, *η*_*p*_^2^ = .110), with higher overall accuracy in the preterm group (*M* = .723, *SD* = .108) than in the term group (*M* = .648, *SD* = .112). Accuracy decreased as trailing mask duration increased, with a significant main effect of mask duration (*F*(3.24, 129.65) = 95.19, *p* < .001, *η*_*p*_^2^ = .704), consistent with object substitution masking. There was also a significant main effect of target–mask polarity condition (*F*(2.47, 98.65) = 9.34, *p* < .001, *η*_*p*_^2^ = .189).

**Figure 2:**
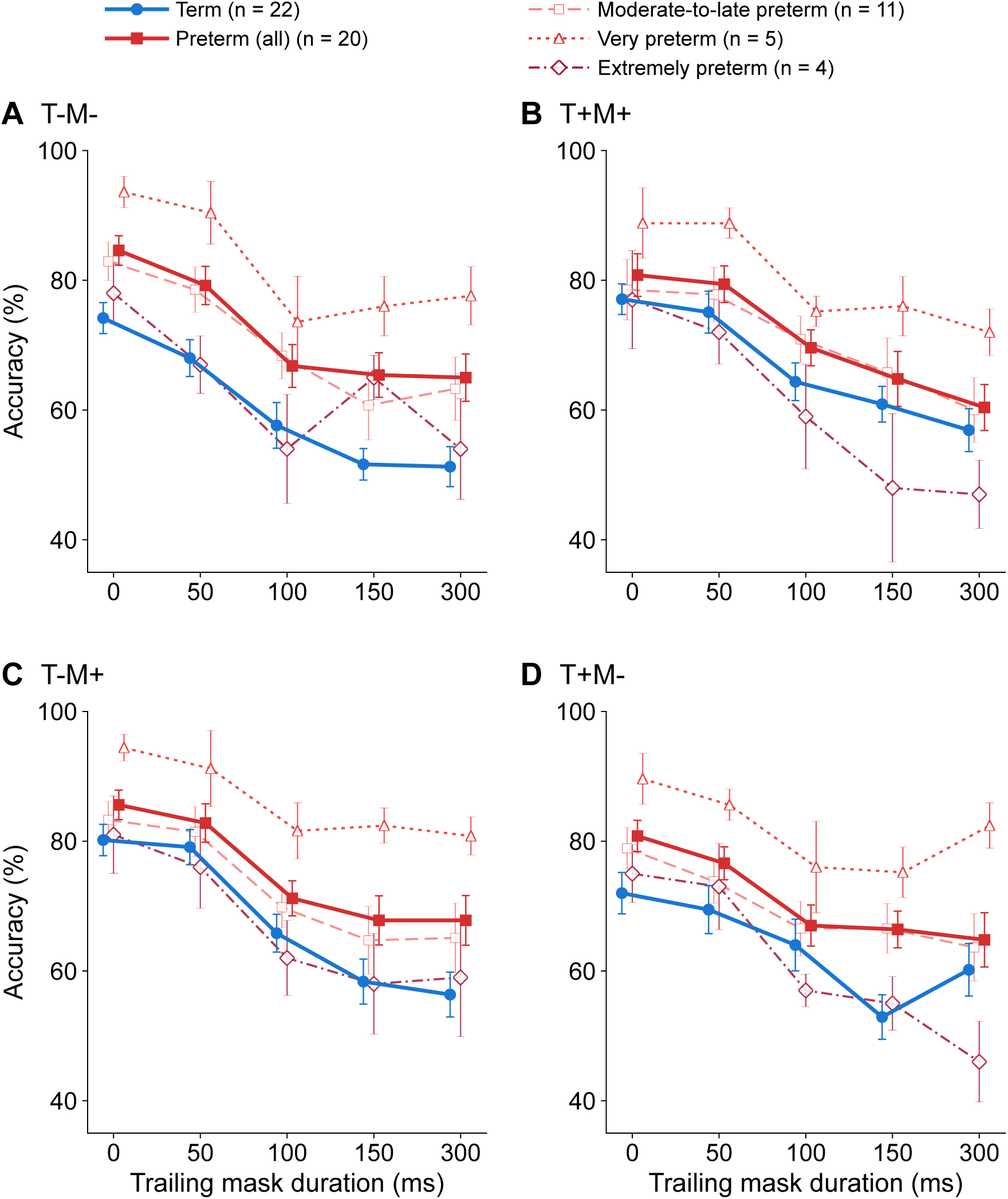
Mean accuracy by trailing mask duration for the (A) T−M−, (B) T+M+, (C) T−M+, and (D) T+M− conditions. Solid lines show the term group (*n* = 22) and the full preterm group (*n* = 20). The dashed, dotted, and dash-dotted lines show the moderate-to-late (*n* = 11), very (*n* = 5), and extremely preterm (*n* = 4) subgroups, respectively. Together, these subgroups constitute the full preterm group. Mask durations are shown at equally spaced categorical positions rather than on a proportional time axis. Error bars represent ±1 SEM across participants within each group and subgroup. T denotes target, and M denotes mask. Minus and plus signs indicate luminance decrements and increments relative to the gray background. Overall, the preterm group showed significantly higher accuracy compared to the term group.

The Group × Contrast Polarity interaction was significant (*F*(2.47, 98.65) = 4.52, *p* = .008, *η*_*p*_^2^ = .101), indicating that the group difference varied across target–mask polarity combinations. The Mask Duration × Contrast Polarity interaction was also significant (*F*(12, 480) = 1.82, *p* = .043, *η*_*p*_^2^ = .043). Neither the Group × Mask Duration interaction (*F*(3.24, 129.65) = 0.92, *p* = .439, *η*_*p*_^2^ = .022), nor the three-way interaction (*F*(12, 480) = 0.89, *p* = .555, *η*_*p*_^2^ = .022) was significant. Separate Group × Mask Duration ANOVAs were then conducted for each target–mask combination.

In the T−M− condition, where both the target and the mask are black, accuracy was higher in the preterm group (*M* = .722, *SD* = .110) than in the term group (*M* = .605, *SD* = .102), with a significant main effect of group (*F*(1, 40) = 12.73, *p* < .001, *η*_*p*_^2^ = .241). The main effect of mask duration was also significant (*F*(4, 160) = 39.26, *p* < .001, *η*_*p*_^2^ = .495). The Group × Mask Duration interaction was not significant (*F*(4, 160) = 0.44, *p* = .776, *η*_*p*_^2^ = .011).

In the T+M+ condition, where both the target and the mask are white, the main effect of mask duration was significant (*F*(4, 160) = 31.08, *p* < .001, *η*_*p*_^2^ = .437). Neither the main effect of group (*F*(1, 40) = 1.46, *p* = .234, *η*_*p*_^2^ = .035), nor the Group × Mask Duration interaction (*F*(4, 160) = 0.05, *p* = .996, *η*_*p*_^2^ = .001), was significant.

In the T−M+ condition, the main effect of mask duration was significant (*F*(4, 160) = 54.48, *p* < .001, *η*_*p*_^2^ = .577). The main effect of group (*F*(1, 40) = 3.72, *p* = .061, *η*_*p*_^2^ = .085), and the Group × Mask Duration interaction (*F*(4, 160) = 1.46, *p* = .217, *η*_*p*_^2^ = .035) were not significant.

In the T+M− condition, the main effect of mask duration was significant (*F*(4, 160) = 24.02, *p* < .001, *η*_*p*_^2^ = .375). Neither the main effect of group (*F*(1, 40) = 3.23, *p* = .080, *η*_*p*_^2^ = .075), nor the Group × Mask Duration interaction (*F*(4, 160) = 1.98, *p* = .099, *η*_*p*_^2^ = .047) was significant.

Although the main effect of mask duration was significant in each contrast polarity condition, indicating the expected OSM effect, the term and preterm groups differed significantly in accuracy only in the T−M− condition. Therefore, the group differences were also examined at each mask duration in this condition, with Bonferroni correction for the five comparisons. Accuracy was higher in the preterm group at all five mask durations, and the difference was significant at 0 ms (*t* (40) = −3.15, *p*_Bonf_ = .015), 50 ms (*t* (40) = −2.74, *p*_Bonf_ = .046), 150 ms (*t* (40) = −3.32, *p*_Bonf_ = .010), and 300 ms (*t* (40) = −2.90, *p*_Bonf_ = .031), but not at 100 ms (*t* (40) = −1.89, *p*_Bonf_ = .332). The largest difference was observed at 150 ms, where mean accuracy was .654 (*SD* = .154) in the preterm group and .516 (*SD* = .114) in the term group.

The exploratory analysis showed a significant main effect of gestational-age group (*F*(3, 38) = 4.70, *p* = .007, *η*_*p*_^2^ = .271). Overall accuracy was .648 (*SD* = .112) in the term group, .710 (*SD* = .103) in the moderate-to-late preterm group, .826 (*SD* = .040) in the very preterm group, and .632 (*SD* = .086) in the extremely preterm group (Figure 2). Bonferroni-adjusted post hoc comparisons showed that accuracy was higher in the very preterm group than in the term group (*p*_Bonf_ = .007) and the extremely preterm group (*p*_Bonf_ = .045). The remaining comparisons were not significant (all *p*_Bonf_ ≥ .262). The Gestational-Age Group × Contrast Polarity interaction was not significant (*F*(7.29, 92.39) = 1.67, *p* = .123, *η*_*p*_^2^ = .116), nor was the Gestational-Age Group × Mask Duration interaction (*p* = .443) or the three-way interaction (*p* = .797).

Control-condition accuracy was analyzed separately for the two cue–target polarity combinations (20 term-born and 20 preterm-born participants per combination). There was no significant group difference in C−T− (*U* = 177.50, *p*_Bonf_ = 1.000) or C+T+ (*U* = 136.50, *p*_Bonf_ = .170), after correction for the two comparisons. Individual accuracy values and group means for the two same-polarity masking conditions at a trailing mask duration of 150 ms, where the largest group difference in the T−M− condition was observed, and the corresponding control conditions are shown in panels B and C of Figure 3, respectively.

**Figure 3:**
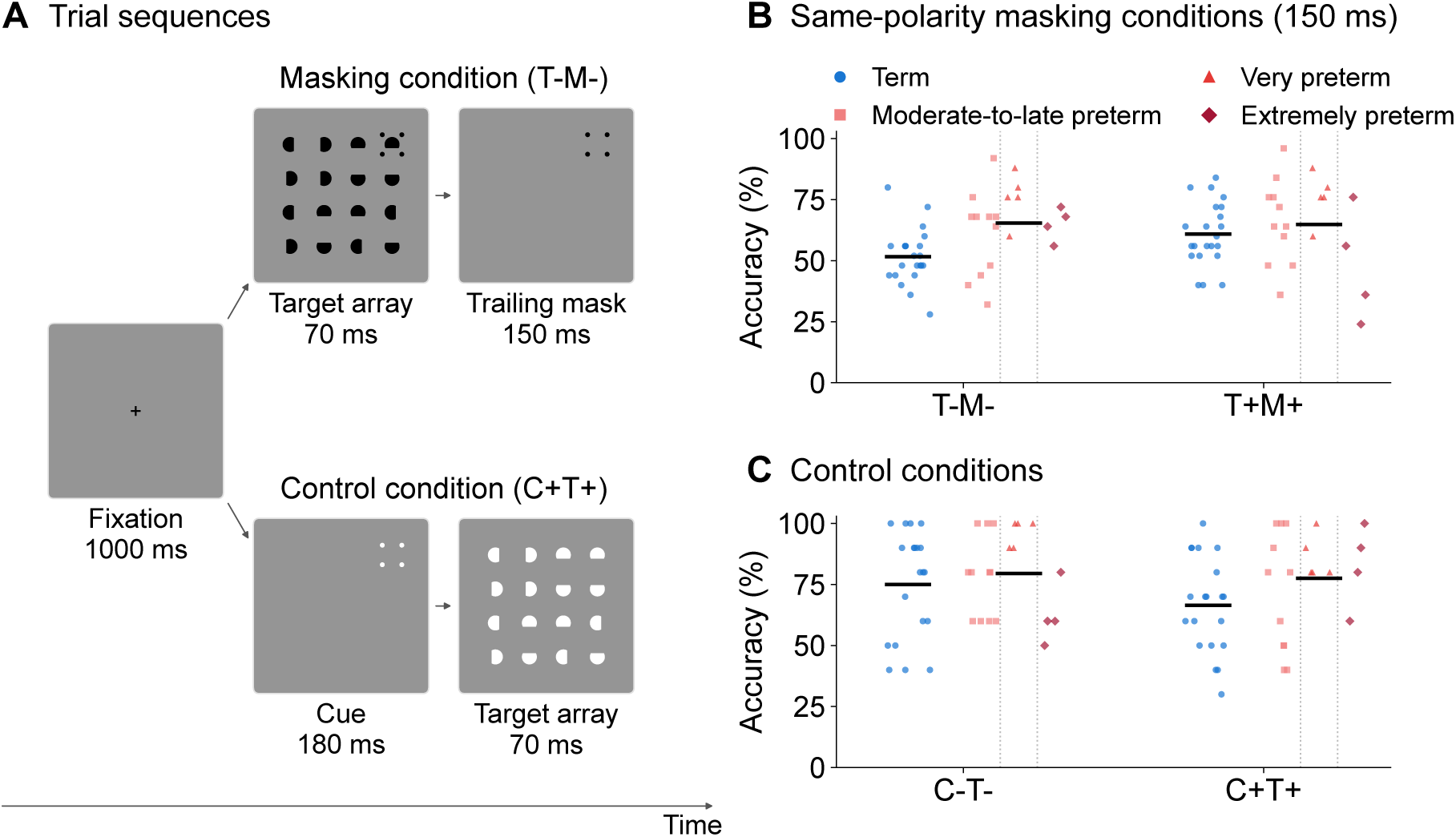
Trial sequences and accuracy in the same-polarity masking and control conditions. (A) Example trial sequences for the masking (T−M−) and control (C+T+) conditions. In the masking condition, the four-dot mask remained on the screen for 150 ms after target array offset. In the control condition, the four-dot cue preceded the target array. (B) Accuracy in the two same-polarity masking conditions (T−M− and T+M+) at the 150-ms mask duration, at which the group difference in the T−M− condition was largest. (C) Accuracy in the two same-polarity control conditions (C−T− and C+T+). Each marker represents an individual participant. Blue circles represent term-born participants, while red squares, triangles, and diamonds represent moderate-to-late, very, and extremely preterm participants, respectively. Vertical dotted lines separate the preterm subgroups. Black horizontal lines indicate the mean accuracy of the term and overall preterm groups. C denotes cue, T denotes target, and M denotes mask. Minus and plus signs indicate luminance decrements and increments relative to the gray background, respectively. Accuracy differed significantly between the term and preterm groups only in the T−M− condition, with the preterm group showing higher accuracy.

Response times (RTs) for correct trials were expressed relative to target offset. Mean RTs across conditions were 736 ms (*SD* = 112) in the term group and 713 ms (*SD* = 94) in the preterm group. The Group × Polarity Condition × Trailing Mask Duration mixed-design ANOVA showed no main effect of group (*F*(1, 40) = 0.52, *p* = .476, *η*_*p*_^2^ = .013), polarity condition (*F*(3, 120) = 1.61, *p* = .190, *η*_*p*_^2^ = .039), or trailing mask duration (*F*(4, 160) = 1.08, *p* = .371, *η*_*p*_^2^ = .026). No interactions were significant (all *p*s ≥ .183).

An exploratory ANOVA for RT with four gestational-age groups (term, moderate-to-late preterm, very preterm, and extremely preterm) likewise showed no main effect of gestational-age group (*F*(3, 38) = 1.59, *p* = .208, *η*_*p*_^2^ = .111) or interactions involving this factor (all *p*s ≥ .635). Mean RTs were 753 ms (*SD* = 100) in the moderate-to-late preterm group, 646 ms (*SD* = 46) in the very preterm group, and 688 ms (*SD* = 78) in the extremely preterm group. RTs across polarity conditions and mask durations are presented in Appendix B (Figure B.1).

### 3.2. Visual function assessment

Mann–Whitney *U* tests showed no significant differences between the term-born (*n* = 21) and preterm-born (*n* = 20) groups across 16 visual assessment measures (all *p*_Bonf_ = 1.000; Appendix Table A.1).

Exploratory one-way ANOVAs comparing the three preterm subgroups showed no significant differences after Bonferroni correction across the 16 visual assessment measures (all *p*_Bonf_ ≥ .268). The smallest unadjusted effect was observed for left-eye visual acuity (*F*(2, 17) = 5.25, *p* = .017), for which a post hoc comparison corrected across the three subgroup pairs indicated a difference between the extremely and very preterm subgroups (*p*_Bonf_ = .015); this comparison should be interpreted with caution because the omnibus effect did not survive correction (Appendix Table A.2).

## 4. Discussion

The present study investigated whether healthy adults born preterm perform differently from term-born adults in an object substitution masking (OSM) paradigm, with a broader aim of examining the potential association between preterm birth and long-lasting alterations in recurrent visual processing. Previous studies have reported differences in visual processing following preterm birth, including motion perception, visuospatial attention, and visuomotor processing (Guzzetta et al., 2009; Sripada et al., 2015; Burstein et al., 2021). These findings have often been discussed in the context of dorsal-stream vulnerability or compensatory neural mechanisms. However, these accounts do not fully explain the wide range of visual perceptual changes reported following preterm birth (see Çimen and Pamir, 2025, for a detailed discussion). The present study therefore considered another neural mechanism that is likely to be affected by preterm birth, namely cortical recurrent processing.

Visual masking provides a behavioral approach to investigating recurrent processing. In OSM, target identification is impaired when the four-dot mask remains visible after target offset, compared with when the target and mask disappear simultaneously (Di Lollo et al., 2000; Goodhew et al., 2013). According to the recurrent-processing account, feedback signals from higher-order visual areas interact with earlier visual areas to refine the initial feedforward representation (Lamme and Roelfsema, 2000; Gilbert and Li, 2013). When the mask persists after target offset, the visual input changes before these recurrent signals return, allowing the mask to interfere with the target representation and impair identification (Di Lollo et al., 2000; Di Lollo, 2014). Consistent with this account, electrophysiological studies have shown that backward masking leaves the initial feedforward response relatively intact while attenuating later neural activity associated with recurrent processing and conscious perception (Fahrenfort et al., 2007). Accordingly, reduced susceptibility to visual masking may occur both when recurrent processing is not yet fully developed, as demonstrated by Nakashima et al. (2021), and when it develops atypically, as we propose may be the case following preterm birth. This could result in better target-identification performance in the presence of a mask. Consistent with this hypothesis, adults born preterm demonstrated higher target-identification accuracy than term-born adults, indicating reduced susceptibility to visual masking. Their reaction times were also numerically shorter, although this difference was not statistically significant.

The present findings do not imply that recurrent processing is absent in adults born preterm because both groups showed a clear decrease in accuracy as mask duration increased, and the absence of a significant group by mask duration interaction indicates that the overall temporal pattern of masking was similar across groups. Thus, the reduced susceptibility to OSM observed in preterm adults may reflect differences in the contribution, timing, or effectiveness of recurrent visual processing, or an altered balance between feedforward and recurrent computations. If perceptual representations in preterm adults rely less on recurrent feedback, or if the timing of this feedback is altered, the persisting mask may have a weaker influence on target representations. Under these conditions, atypical recurrent processing could paradoxically result in better behavioral performance. Thus, the higher accuracy observed in the preterm group should not be interpreted as evidence of superior visual functioning, but rather as a possible behavioral signature of altered recurrent information processing. Findings from a developmental study are consistent with this possibility. Nakashima et al. (2021) found that infants younger than seven months were less susceptible to masking than older infants and adults, attributing this effect to the immaturity of recurrent visual processing early in development. A similar pattern observed in adults born preterm in the present study raises the possibility that reduced susceptibility to masking in both studies reflects a similar underlying mechanism involving an atypical contribution of recurrent visual processing.

The results of the visual assessment battery and performance in the control condition, in which a preliminary cue was presented without a subsequent mask, are important for interpreting findings of this study. Although the preterm group showed higher accuracy on the OSM task, no statistically significant group differences were observed in the broader visual measures or in the control condition between term and preterm groups. These findings suggest that the reduced susceptibility to masking in the preterm group does not reflect a general advantage in visual functioning.

It is worth noting that the preterm group also performed better when the target and mask disappeared simultaneously, which raises the possibility that the group difference may not be attributable solely to masking by the trailing mask. For instance, other factors such as crowding may provide an additional explanation, as the masks in our paradigm may also have crowded the target due to their spatial proximity. The visual system recognizes objects by detecting and integrating their features, and object identification is possible only within an uncrowded window, defined by the critical spacing between objects. When objects are too close together, features from neighboring objects may become confused, resulting in crowding and consequently impaired identification (Pelli and Tillman, 2008). Importantly, crowding involves not only early sensory interactions but also top-down modulation of visual processing (Han and Luo, 2019). Thus, alterations in recurrent processing following preterm birth may also influence susceptibility to crowding. The significant group difference in the T−M− condition when the target and mask disappeared simultaneously may be consistent with this possibility. In line with this interpretation, Chakravarthi and Cavanagh (2009) showed that crowding is not an early visual process, yet it occurs before object substitution masking.

The preterm advantage in the present study was not uniform across gestational-age subgroups. The very preterm group showed the highest accuracy, whereas accuracy in the extremely preterm group was closer to that of the term group. Performance, therefore, did not linearly improve as gestational age decreased. One possibility for this pattern is that the timing of preterm birth intersects with different stages of visual circuit development (Bourne et al., 2024). Previous research has shown that feedforward connections are established early in development, whereas feedback connections undergo more prolonged development (Burkhalter, 1993; Barone et al., 1996), while long-range local connections within V1 also develop over an extended period (Burkhalter et al., 1993). In addition, in-utero imaging has shown a peak increase in thalamocortical functional connectivity between 29 and 31 weeks gestation (Taymourtash et al., 2023). This connectivity is critical for the transmission of sensory information to the cortex and may therefore contribute to the development of feedforward processing. Notably, individuals in the extremely preterm group were born before this period of substantial thalamocortical connectivity development, which may affect the typical development of both feedforward and feedback processing. Their poorer performance may therefore be related, at least in part, to atypical feedforward processing. Although these observations provide developmental context for the subgroup pattern, the findings should be interpreted cautiously given the small sample sizes of the very and extremely preterm groups (*n* = 5 and *n* = 4, respectively). Larger samples will be needed to determine whether the observed differences between these groups reflect distinct developmental patterns.

Evidence also suggests that preterm birth can alter the timing of cortical maturation. For example, Witteveen et al. (2023) reported accelerated maturation of spontaneous and resting activity in visual cortex following preterm birth. This finding is relevant to the present interpretation because visual cortical connections continue to develop well after birth. Altered maturation following preterm birth may therefore have lasting consequences for the organization of feedforward and feedback interactions. This possibility is also consistent with reports of altered structural and functional connectivity in individuals born preterm, including differences in white-matter pathways related to visual processing (Chandwani et al., 2022; Ingvaldsen et al., 2024).

Other cognitive mechanisms may also contribute to OSM performance. Visual short-term memory and selective attention have both been implicated in masking, and both have been reported to differ following preterm birth. For example, OSM has been linked to interference with the consolidation of target information into visual short-term memory (Harris et al., 2013). Also, adults born very preterm have been reported to show reduced visual short-term memory capacity and selective attentional differences (Finke et al., 2015). However, these differences alone do not provide a straightforward explanation for the present findings. If poorer memory or attentional functioning were the primary determinant of performance, lower rather than higher accuracy would be expected in the preterm group. These mechanisms may contribute to overall performance, but they are unlikely to fully explain the reduced susceptibility to masking in the preterm group.

The object-updating account offers an alternative explanation for the OSM, proposing that the target and mask are initially represented as a single object, which is subsequently updated as visual information changes (Goodhew, 2017). Importantly, object updating process is thought to involve recurrent interactions between visual areas. Thus, even if object updating underlies the masking effect, reduced susceptibility to OSM in the preterm group could still reflect differences in recurrent processing. Importantly, however, the group difference in OSM observed in the present study depended on target–mask contrast polarity. A significant group difference was observed only in the T−M− condition, in which both the target and the mask were black. This polarity-specific pattern of group differences does not readily fit the object-updating account. If target–mask similarity were the primary determinant of masking, similar and stronger masking effects would be expected in the same-polarity conditions than in the different-polarity conditions. Instead, the group difference was pronounced when both the target and mask were black, but not when both were white. This asymmetry suggests that factors beyond object updating may contribute to the observed pattern.

Visual processing exhibits well-documented asymmetries in the responses to luminance increments and decrements (Chubb and Nam, 2000; Zaghloul et al., 2003; Rudd, 2013; Sato et al., 2016). Decremental stimuli, mainly processed through the OFF-pathway, can be detected at lower thresholds under certain luminance conditions (Short, 1966), are processed more rapidly (Komban et al., 2011; Rekauzke et al., 2016), and elicit stronger responses in the primary visual cortex than incremental stimuli, which are processed through the ON-pathway (Yeh et al., 2009). This asymmetry may be relevant to the present findings, as the strongest group difference emerged when both the target and mask were black (luminance decrements), whereas no comparable difference was observed when both were white (luminance increments). This raises the possibility that preterm birth may be associated with differences in processing luminance decrements, potentially extending to recurrent interactions involved in OFF-pathway processing.

Using a metacontrast masking paradigm combined with EEG, Aydin et al. (2021) showed that contrast polarity affects the temporal profile of masking. Their EEG analyses revealed early (160–300 ms) occipital and parieto-occipital activity, followed by later (300–550 ms) parietal and centro-parietal activity associated with polarity-dependent masking effects. Because these neural responses occurred well after the initial feedforward stage, the authors interpreted their findings as evidence for the involvement of late recurrent inhibitory mechanisms in metacontrast masking. Aydin et al. (2021) further proposed that stronger OFF-pathway responses may enhance sustained within-channel inhibition. Accordingly, decremental stimuli may engage recurrent inhibition differently from incremental stimuli. If preterm birth alters recurrent visual processing, these polarity-dependent differences may be particularly evident when strong OFF-pathway activation is followed by recurrent inhibition, potentially explaining the pronounced group difference in the black target–black mask condition.

This interpretation remains speculative, though, as the present study did not directly assess ON- and OFF-pathway activity or measure the neural responses underlying the observed group differences. Therefore, the findings do not provide evidence of a selective alteration in OFF-pathway function following preterm birth. Rather, they raise the possibility that the interaction between processing of luminance decrements and recurrent masking differs between term and preterm groups. Future studies that combine incremental and decremental stimuli with electrophysiological measures, such as EEG, could directly investigate this possibility.

The present findings are consistent with the possibility that preterm birth is associated with long-lasting differences in visual perception that extend into adulthood, even among otherwise healthy individuals born preterm. The observed differences in OSM performance point to recurrent visual processing as one potential contributor to these differences, offering a possible neural mechanism for the visual-perceptual outcomes associated with preterm birth. The findings also highlight the importance of assessing visual processing beyond conventional measures such as visual acuity. The absence of robust group differences across the broader visual assessment battery, alongside the clear difference in OSM performance, suggests that differences in cortical visual processing may not necessarily be captured by standard visual assessments.

## CRediT authorship contribution statement

Elif Sude Bayram: Data curation, Formal analysis, Investigation, Methodology, Software, Validation, Visualization, Writing – original draft, Writing – review and editing. Nisanur Bilgiç: Formal analysis, Investigation, Methodology, Writing – original draft. Gülsüm Tuba Su: Data curation, Investigation, Methodology, Software, Validation, Writing – review and editing. Zahide Pamir: Conceptualization, Formal analysis, Funding acquisition, Investigation, Methodology, Project administration, Resources, Supervision, Validation, Writing – original draft, Writing – review and editing.

## Data availability

The informed consent obtained from participants did not include public data sharing. The data supporting the findings of this study are therefore available from the corresponding author upon request.

## Declaration of generative AI and AI-assisted technologies in the manuscript preparation process

During the preparation of this work, the authors used ChatGPT (OpenAI) and Claude (Anthropic) for language editing and the development and refinement of figure-generation code. After using these tools, the authors reviewed and edited the content as needed and take full responsibility for the content of the published article.

## Acknowledgements

The authors would like to thank Peter J. Bex and Jan Skerswetat for generously sharing the FInD and AIM visual assessment batteries used in the study.

## Appendix A. Visual assessment battery

**Table A.1:**
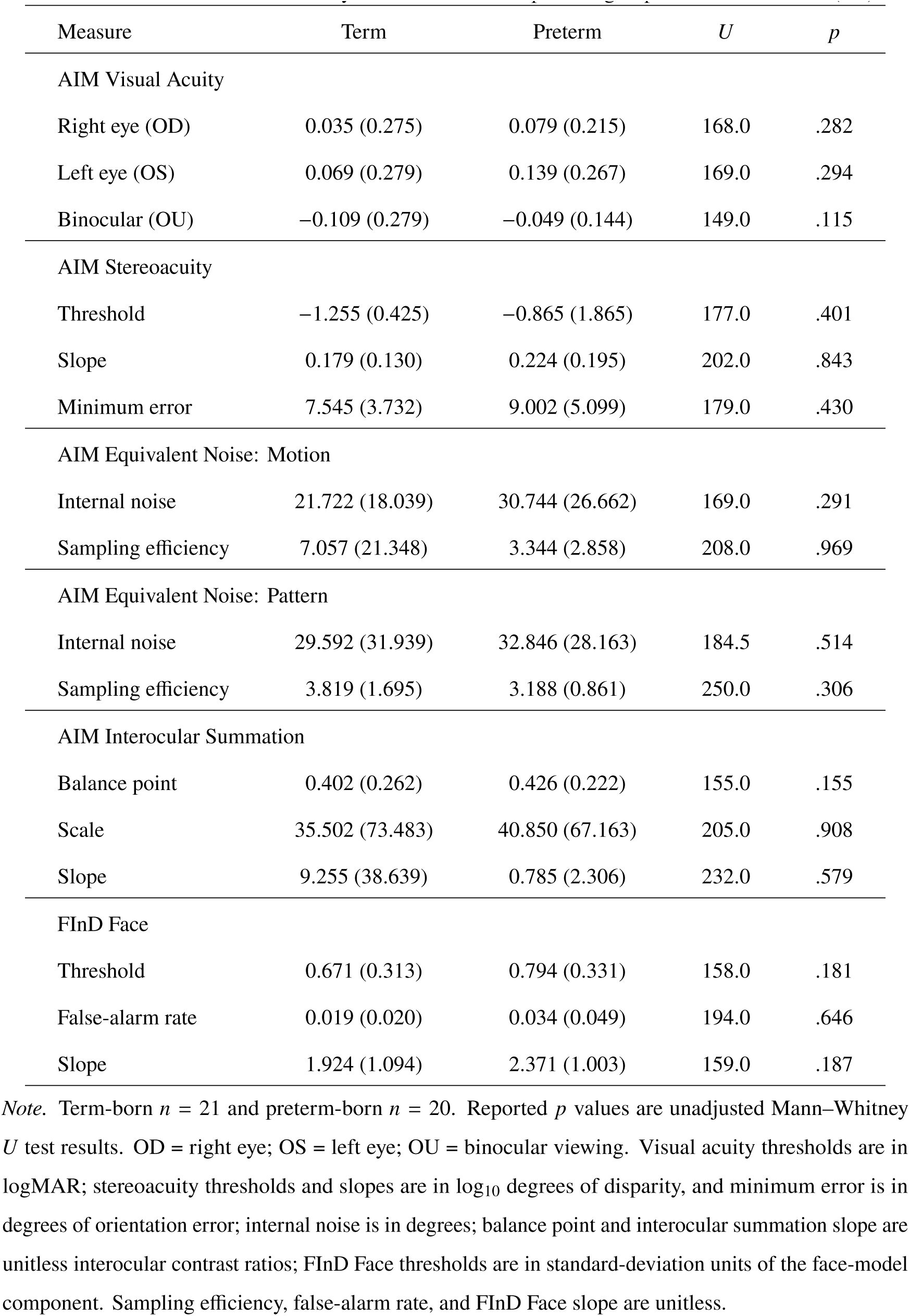
Visual assessment battery results for term and preterm groups. Values are means (SD).

**Table A.2:** Visual assessment battery results across preterm subgroups. Values are means (SD).

| Measure | Moderate-to-late Preterm | Very Preterm | Extremely Preterm | *F*(2, 17) | *p* |
|---|---|---|---|---|---|
| AIM Visual Acuity |  |  |  |  |  |
| Right eye (OD) | 0.089 (0.196) | −0.035 (0.210) | 0.193 (0.261) | 1.31 | .295 |
| Left eye (OS) | 0.128 (0.250) | −0.063 (0.097) | 0.419 (0.240) | 5.25 | .017 |
| Binocular (OU) | −0.056 (0.102) | −0.138 (0.170) | 0.083 (0.148) | 3.26 | .063 |
| AIM Stereoacuity |  |  |  |  |  |
| Threshold | −1.240 (0.329) | −1.307 (0.322) | 0.718 (4.165) | 1.99 | .167 |
| Slope | 0.224 (0.213) | 0.197 (0.179) | 0.260 (0.207) | 0.11 | .900 |
| Minimum error | 8.474 (3.473) | 8.905 (7.750) | 10.575 (6.326) | 0.23 | .797 |
| AIM Equivalent Noise: Motion |  |  |  |  |  |
| Internal noise | 29.200 (21.150) | 29.400 (33.930) | 36.680 (37.640) | 0.11 | .894 |
| Sampling efficiency | 3.838 (2.969) | 3.742 (3.505) | 1.487 (0.466) | 1.06 | .367 |
| AIM Equivalent Noise: Pattern |  |  |  |  |  |
| Internal noise | 39.250 (26.796) | 12.730 (9.527) | 40.380 (40.107) | 1.86 | .187 |
| Sampling efficiency | 2.989 (0.718) | 3.319 (0.792) | 3.572 (1.331) | 0.73 | .496 |
| AIM Interocular Summation |  |  |  |  |  |
| Balance point | 0.383 (0.108) | 0.455 (0.311) | 0.510 (0.357) | 0.51 | .610 |
| Scale | 18.770 (11.970) | 101.340 (120.920) | 25.950 (20.350) | 3.41 | .057 |
| Slope | 0.141 (0.135) | 2.725 (4.349) | 0.132 (0.182) | 2.81 | .088 |
| FInD Face |  |  |  |  |  |
| Threshold | 0.763 (0.309) | 0.665 (0.325) | 1.040 (0.349) | 1.63 | .225 |
| False-alarm rate | 0.049 (0.063) | 0.013 (0.007) | 0.019 (0.017) | 1.14 | .344 |
| Slope | 2.372 (0.925) | 1.846 (0.954) | 3.025 (1.130) | 1.64 | .224 |

*Note.* Moderate-to-late preterm *n* = 11, very preterm *n* = 5, and extremely preterm *n* = 4. The *F* and *p* columns report separate one-way ANOVAs comparing these three subgroups. The *p* values are unadjusted across the 16 battery measures. OD = right eye; OS = left eye; OU = binocular viewing. Visual acuity thresholds are in logMAR; stereoacuity thresholds and slopes are in log_10_ degrees of disparity, and minimum error is in degrees of orientation error; internal noise is in degrees; balance point and interocular summation slope are unitless interocular contrast ratios; FInD Face thresholds are in standard-deviation units of the face-model component. Sampling efficiency, false-alarm rate, and FInD Face slope are unitless.

## Appendix B. Reaction time across masking conditions

**Figure B.1:**
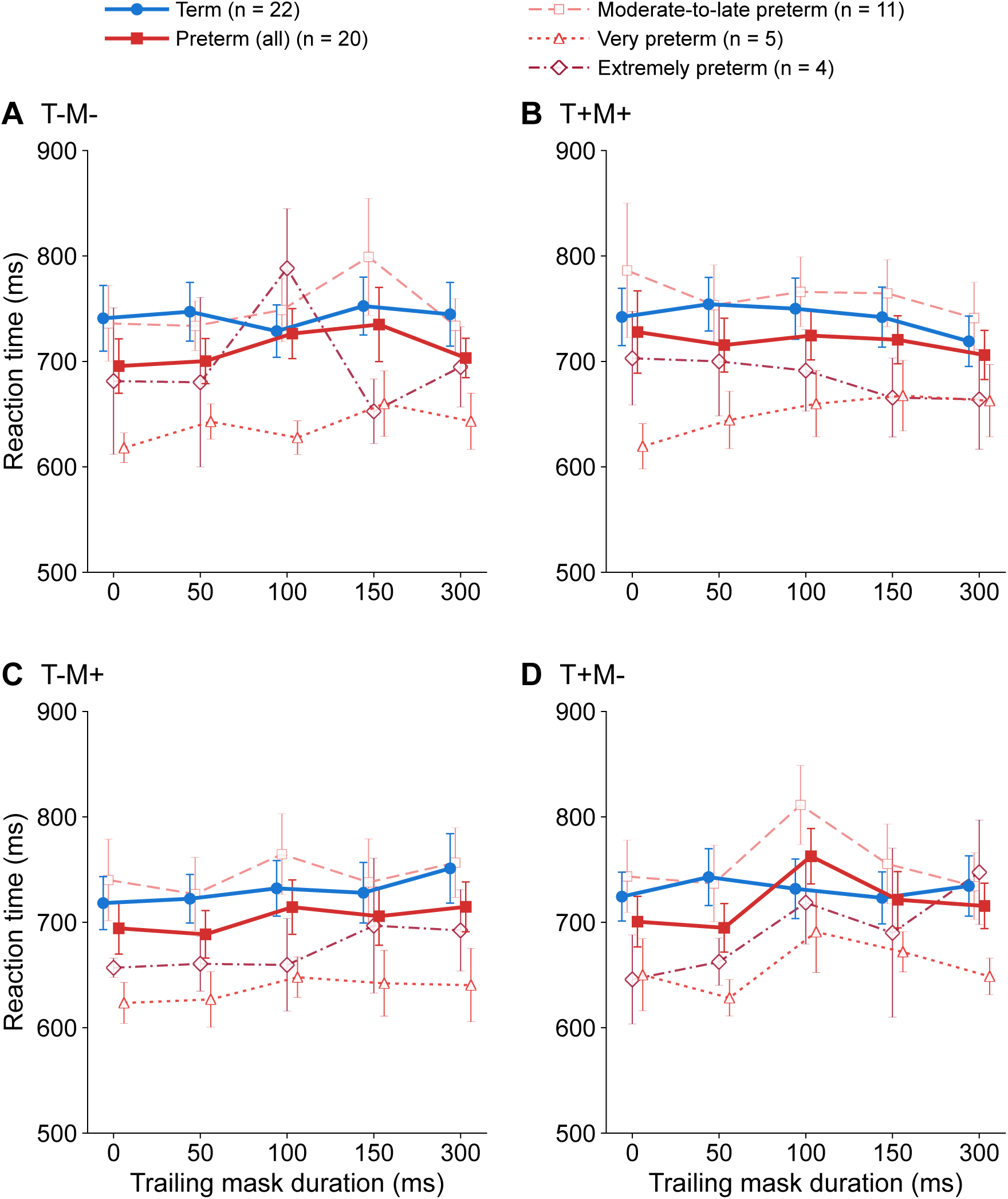
Mean reaction time as a function of trailing mask duration for each target–mask polarity combination: (A) T−M−, (B) T+M+, (C) T−M+, and (D) T+M−. The term and combined preterm groups are shown alongside the moderate-to-late, very, and extremely preterm subgroups. Mask durations are shown at equally spaced categorical positions rather than on a proportional time axis. Error bars indicate the standard error of the mean across participants. Reaction times are expressed in milliseconds.

